# Multimodal dissection of the γ-globin promoters identifies mechanisms of fetal hemoglobin reactivation

**DOI:** 10.64898/2026.12.10.773162

**Authors:** Basheer Becerra, Ting Wu, Zain M. Patel, Eric Che, Marlena Starrs, Gue-Ho Hwang, Sébastien Levesque, Sabine Studer, Steve Coyne, Jing Zeng, Sandra Wittibschlager, Lucas F. DaSilva, Jonathan D. Rosen, Jessica L. Bell, A. Trent Ledford, Sean Jones, Justin Delano, Guillaume Lettre, Richard I. Sherwood, Karen Mohlke, Michael I. Love, Hyejung Won, Davide Seruggia, Luca Pinello, Daniel E. Bauer

## Abstract

Natural variants associated with hereditary persistence of fetal hemoglobin (HPFH) in the *HBG1* and *HBG2* promoters have identified regulatory sequences that reactivate γ-globin. Therefore, comprehensively interrogating the effects of individual variants across these promoter sequences could define the regulatory logic that governs γ-globin reactivation. To resolve the effects of individual substitutions, we combined dense adenine and dual base-editing mutagenesis in a human erythroid reporter line with two variant-level analyses. We have developed *CRISPR-Millipede* and *CRISPR-Centipede* to estimate variant-level effects from edited endogenous alleles and guide-linked editing sensor sequences, respectively. From the primary hits of the base-editor screens, we have performed follow-up massively parallel reporter assays (MPRA), *BPNet* sequence-to-function models of transcription factor binding and accessibility, and prime-editing saturation mutagenesis to further dissect the regulatory grammar of functional sites. At the distal BCL11A binding site, endogenous prime-editing saturation identified enrichment of alleles that create a GATA1 recognition sequence while altering the repressor BCL11A site. Two GATA1-installing designs produced 37.4–62.3% fetal hemoglobin (HbF) in erythroid cells differentiated from primary human CD34⁺ cells, compared with 11.7% in the control. Altogether, we demonstrate how in-situ, ex-situ, and in-silico mutagenesis approaches can uncover the regulatory grammar of the *HBG1* and *HBG2* promoters and resolve distinct routes to γ-globin reactivation.

## Introduction

Natural variation in fetal hemoglobin (HbF) expression is a major modifier of disease severity in sickle cell disease and β-thalassemia. Sustained γ-globin expression inhibits sickle hemoglobin polymerization and compensates for deficient β-globin production. Genetic association studies have identified HbF-associated variants at the *BCL11A*, *HBS1L–MYB*, and β-globin loci, many of which reside within noncoding regulatory elements. In adult erythroid cells, BCL11A directly represses γ-globin transcription through binding to the *HBG1* and *HBG2* promoters. Naturally occurring nondeletional hereditary persistence of fetal hemoglobin (HPFH) variants disrupt repressor binding or create de novo transcriptional activator binding sites within these promoters, providing a genetic foundation for therapeutic HbF induction^1–9^. However, the broader sequence determinants of γ-globin regulation and the extent to which distinct regulatory mechanisms can be exploited to maximize HbF induction remain incompletely understood.

CRISPR-based saturation mutagenesis has emerged as a powerful approach for dissecting the functional architecture of cis-regulatory elements. However, the allelic heterogeneity generated by nuclease-mediated editing and restrictive protospacer adjacent motif (PAM) requirements limit the resolution and comprehensiveness of conventional CRISPR screens. Base editing enables systematic interrogation of nucleotide substitutions^10^, while the near-PAMless Cas9 variant SpRY substantially expands the accessible sequence space^11^. Nevertheless, base editors frequently introduce multiple substitutions within a single target sequence, complicating the assignment of phenotypic effects to individual variants. To address these limitations, we extended CRISPR-Millipede to infer variant effects from endogenous edited allele counts and developed CRISPR-Centipede to estimate variant effects using the edited sequences of target-mimicking sensors incorporated into sgRNA cassettes^11–16^.

Here, we establish an integrative functional genomics framework to systematically dissect the cis-regulatory architecture of the γ-globin promoters at nucleotide resolution. By integrating saturation base editing, endogenous and sensor-based variant effect measurements, lentiviral massively parallel reporter assays (lentiMPRA), and erythroid sequence-based predictive models, we characterize the functional consequences of promoter variation and investigate the underlying regulatory mechanisms. We further employ endogenous prime editing saturation mutagenesis to explore a broader sequence space at the distal BCL11A binding motif, identifying optimized strategies that combine relief of transcriptional repression with the installation of transcriptional activator motifs. Finally, we demonstrate the therapeutic potential of these strategies by achieving robust HbF induction in erythroid cells differentiated from primary human CD34⁺ hematopoietic stem and progenitor cells (HSPCs)^17–23^. Together, our study provides a high-resolution functional map of γ-globin promoter regulation and establishes a framework for translating regulatory sequence information into rationally designed therapeutic genome editing strategies.

## Results

### Dense base editing maps HbF regulatory sequences at variant resolution

To systematically identify cis-regulatory sequences and transcription factor binding motifs governing HbF expression, we performed high-resolution base editing saturation mutagenesis of the *HBG1/HBG2* promoters in HUDEP-2 adult-type erythroid progenitor cells using the adenine base editor ABE8e-SpRY and the dual base editor TadDE-SpRY^11,15,16^ (Figure 1A). The near-PAMless targeting capability of SpRY, together with the complementary nucleotide conversion profiles of the two base editors, enabled comprehensive interrogation of promoter sequences.

**Figure 1.**
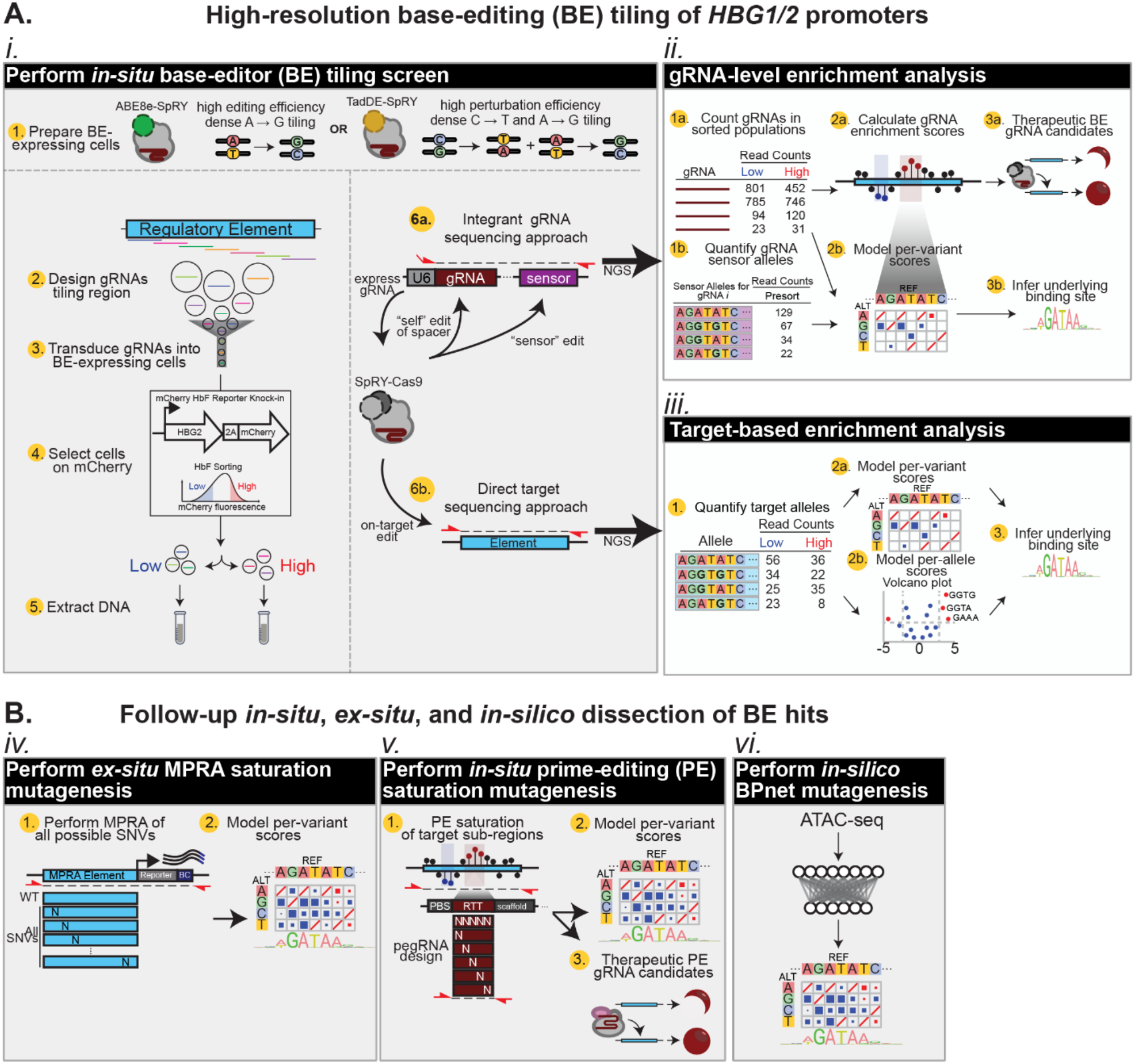
Multi-modal base-editing tiling screen strategy at the *HBG1/2* promoters. (A-B) Overview of the screen and downstream analysis workflow. (i) Base-editor-expressing HUDEP-2 *HBG2*-2A-mCherry reporter cells are transduced with a gRNA library tiling all -NNN protospacers across the *HBG1/2* promoter region, using ABE8e-SpRY for dense A>G mutagenesis or TadDE-SpRY for dense combined C>T and A>G mutagenesis; cells are sorted on mCherry fluorescence and genomic DNA is prepared for two parallel sequencing readouts, of the gRNA integrant (7a), in which SpRY-Cas9 edits both the protospacer itself (“self” edit) and the adjacent target-mimicking sensor (“sensor” edit), and of the endogenous target site (7b). (ii) gRNA-level enrichment analysis: gRNA counts in the sorted populations are used to calculate per-gRNA enrichment scores and to nominate therapeutic base-editing gRNA candidates, while sensor alleles for each gRNA are used by CRISPR-Centipede to model per-variant scores and infer the underlying binding site. (iii) Target-based enrichment analysis: endogenous target alleles are quantified, modelled per allele and per variant by CRISPR-Millipede, and used to infer the underlying binding site. (iv) Ex-situ MPRA saturation mutagenesis, in which every possible single-nucleotide variant of an element is tested against a barcoded minimal-promoter reporter to derive per-variant scores. (v) In-situ prime-editing saturation mutagenesis of target sub-regions, in which a pegRNA library installs randomized alleles to derive per-variant scores and nominate therapeutic prime-editing candidates. (vi) In-silico saturation mutagenesis using a BPNet model trained on ATAC-seq and transcription factor binding data.

The sgRNA library comprised 1,138 guides tiling the *HBG1/HBG2* promoters, with each sgRNA cassette incorporating a target-mimicking sensor to enable simultaneous quantification of sgRNA abundance and associated editing outcomes. Following base editing and erythroid differentiation, cells were separated into mCherry-low, mCherry-medium, and mCherry-high populations based on *HBG2* reporter expression. Both the integrated sgRNA cassettes and endogenous target regions were sequenced in presort and sorted populations^14,24,25^.

We employed three complementary analytical approaches to quantify the functional consequences of promoter perturbations: (1) sgRNA-level enrichment analysis to identify functional regulatory regions and candidate therapeutic guides; (2) sensor-based variant-level analysis using CRISPR-Centipede to infer the effects of individual nucleotide substitutions; and (3) endogenous target-based analysis using CRISPR-Millipede to directly resolve variant- and allele-level effects at the native genomic loci. Together, these approaches enabled functional interrogation of γ-globin promoter sequences at guide, variant, and allele resolution.

To further dissect the regulatory mechanisms underlying base editing hits, we integrated three complementary approaches: ex-situ saturation mutagenesis using lentiviral massively parallel reporter assays (lentiMPRA), in-situ saturation mutagenesis using prime editing, and in-silico sequence-based predictions using ChromBPNet trained on erythroid chromatin accessibility data^19^. This multimodal framework enabled cross-validation of variant effects, inference of underlying transcription factor binding motifs, and exploration of sequence combinations beyond the nucleotide conversion constraints of base editing, ultimately informing the rational design of optimized genome editing strategies for HbF induction (Figure 1A).

We first generated a reporter cell line carrying an *HBG2*-2A-mCherry knock-in reporter (Figure 2A). Genotypic characterization and comparison of *HBG2* transcript levels with mCherry fluorescence validated the use of mCherry as a readout of *HBG2* expression. We subsequently established cell lines stably expressing base editors. Following transduction with lentiviral sgRNA libraries at varying multiplicities of infection (MOIs), HUDEP-2 cells were cultured in erythroid differentiation medium (EDMII) for 14 days to allow for efficient editing and phenotypic development (Supplementary Figure 1A). Cells were then separated by fluorescence-activated cell sorting (FACS) into mCherry-high, mCherry-medium, and mCherry-low populations, using an *AAVS1*-targeting sgRNA as a neutral negative control and sg1620, targeting the GATA1::TAL1 binding site within the *BCL11A* +58 enhancer, as a positive control to establish FACS gates (Figure 2B). Genomic DNA (gDNA) was extracted from each sorted population and the presort population, followed by separate amplicon sequencing of integrated sgRNA sequences and their corresponding target regions. The extracted gDNA was allocated between the two amplicon sequencing workflows to ensure sufficient sgRNA and target allele coverage. Vector copy numbers (VCNs) were determined by ddPCR using presort cells. Across the screened libraries, mean presort sensor editing efficiencies were 57.7% and 52.3% for ABE8e-SpRY and TadDE-SpRY, respectively. ABE8e-SpRY predominantly induced A-to-G substitutions, whereas TadDE-SpRY induced both A-to-G and C-to-T substitutions in the sensor sequences (Supplementary Figure 1B).

**Figure 2.**
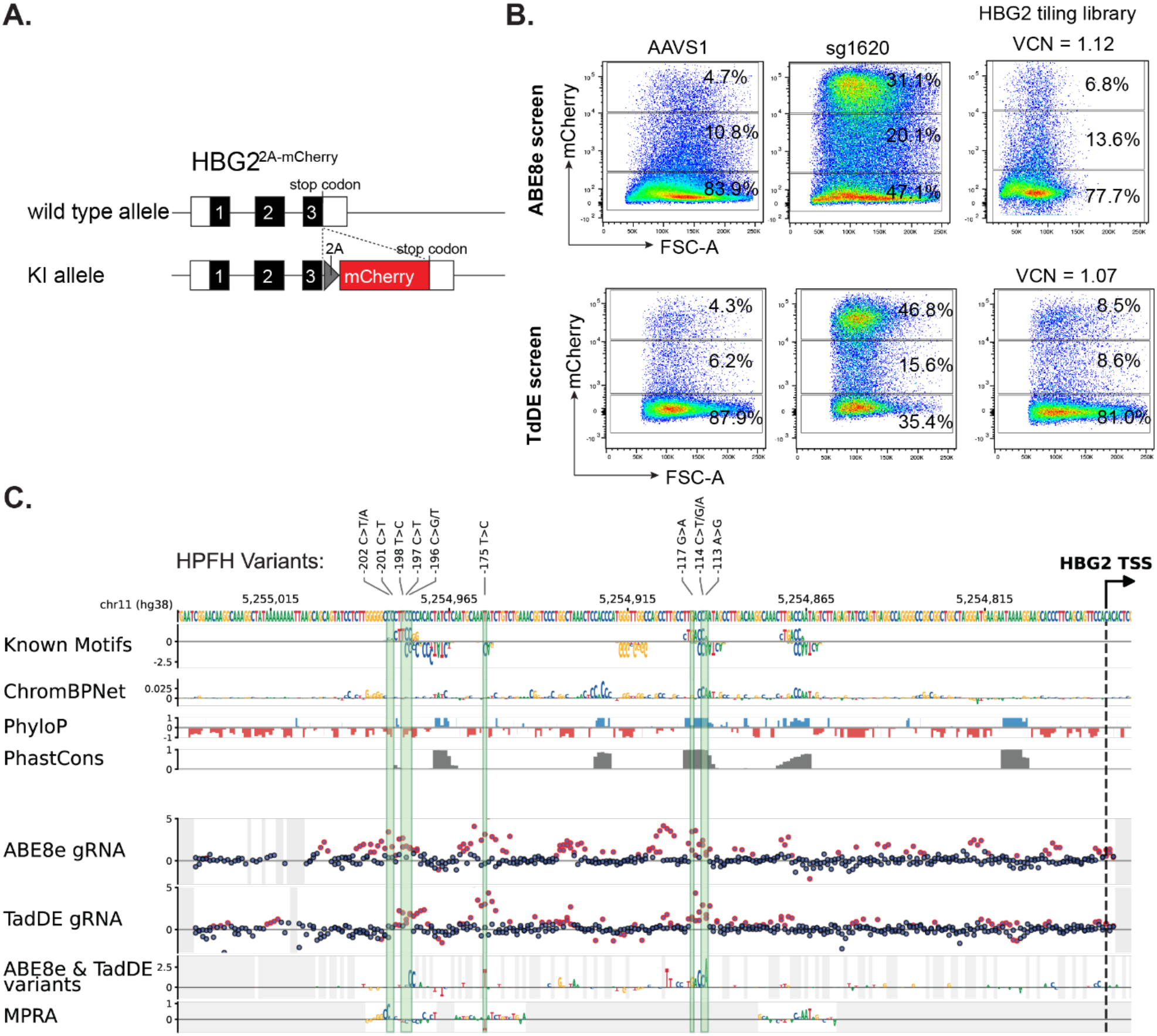
Base-editing tiling screen of the *HBG1/2* promoters. (A) *HBG2*-2A-mCherry knock-in reporter. The wild-type allele and the knock-in allele, in which a 2A-mCherry cassette is inserted in frame ahead of the stop codon in exon 3. (B) Representative screen sorting. mCherry against forward scatter for ABE8e-SpRY (top) and TadDE-SpRY (bottom) HUDEP-2 reporter cells transduced with the AAVS1-targeting negative control guide, the sg1620 positive control guide, or the *HBG2* tiling library, with the percentage of cells in the low, medium and high mCherry gates annotated and the library vector copy number (VCN) given. (C) Multi-modal mutagenesis across the *HBG1/2* promoter region. Nondeletional HPFH variants are marked above the reference sequence and known transcription-factor motifs from reported literature are shown (PWMs based on JASPAR 2024). Per-variant ChromBPNet scores are DeepSHAP contribution scores from the count-profile neural network trained on HUDEP-2 ATAC-seq. PhyloP and PhastCons give estimates of evolutionary conservation across primate species. Per-gRNA HbF enrichment scores are MAGeCK log2 fold changes between the HbF-high and HbF-low populations modelled on all biological replicates per editor (points outlined in red at FDR <= 0.1). Per-variant HbF enrichment scores are CRISPR-Millipede beta coefficients between the HbF-high and HbF-low populations modelled on all biological replicates per editor (position shaded grey if editing frequency < 0.2%), with beta coefficients represented as reference-nucleotide letter height. Per-variant MPRA activity scores are mpra-lm log2 fold changes between alternative and reference sequence modelled on all biological replicates (positions shaded grey where alternative variants were not tested), with the maximum per-position alternative-variant score represented as reference-nucleotide letter height.

Normalized guide counts from the reporter-high and reporter-low populations were compared with MAGeCK^26^. The *HBG1/HBG2* library contained 168 ABE8e-SpRY hits (14.2%) and 180 TadDE-SpRY hits (15.2%) at FDR ≤ 0.1. Mean pairwise replicate R² among these hits was 0.69 for ABE8e and 0.59 for TadDE. To infer variant effects without a separate endogenous amplicon for each locus, we modeled guide enrichment as a function of editing frequencies measured in the guide-linked sensor. CRISPR-Centipede uses ridge regression to stabilize estimates when neighboring substitutions co-occur.

### Multimodal profiling recovers HPFH mechanisms at the HBG promoters

The *HBG1/HBG2* promoters contain naturally occurring HPFH variants that modulate ZBTB7A or KLF1 binding near −200, install a TAL1 E-box at −175, or disrupt the distal BCL11A motif near −115. We compared base-editing effects with lentiMPRA, factor-specific BPNet predictions, chromatin accessibility predictions from ChromBPNet, and CUT&RUN and ATAC-seq profiles (Figure 3). The −200 cluster and distal BCL11A site showed occupancy and sequence-attribution patterns consistent with their known regulators. ZBTB7A BPNet predicted reduced binding for most HPFH alleles at the −200 cluster. For −198T>C, the models predicted an increase in ZBTB7A signal alongside a stronger KLF1 signal, consistent with prior evidence for KLF1 recruitment. At the distal BCL11A site, −114C>T and −117G>A decreased predicted BCL11A binding and showed positive variant estimates in the endogenous and sensor-based analyses^7–9,18,27–29^.

**Figure 3.**
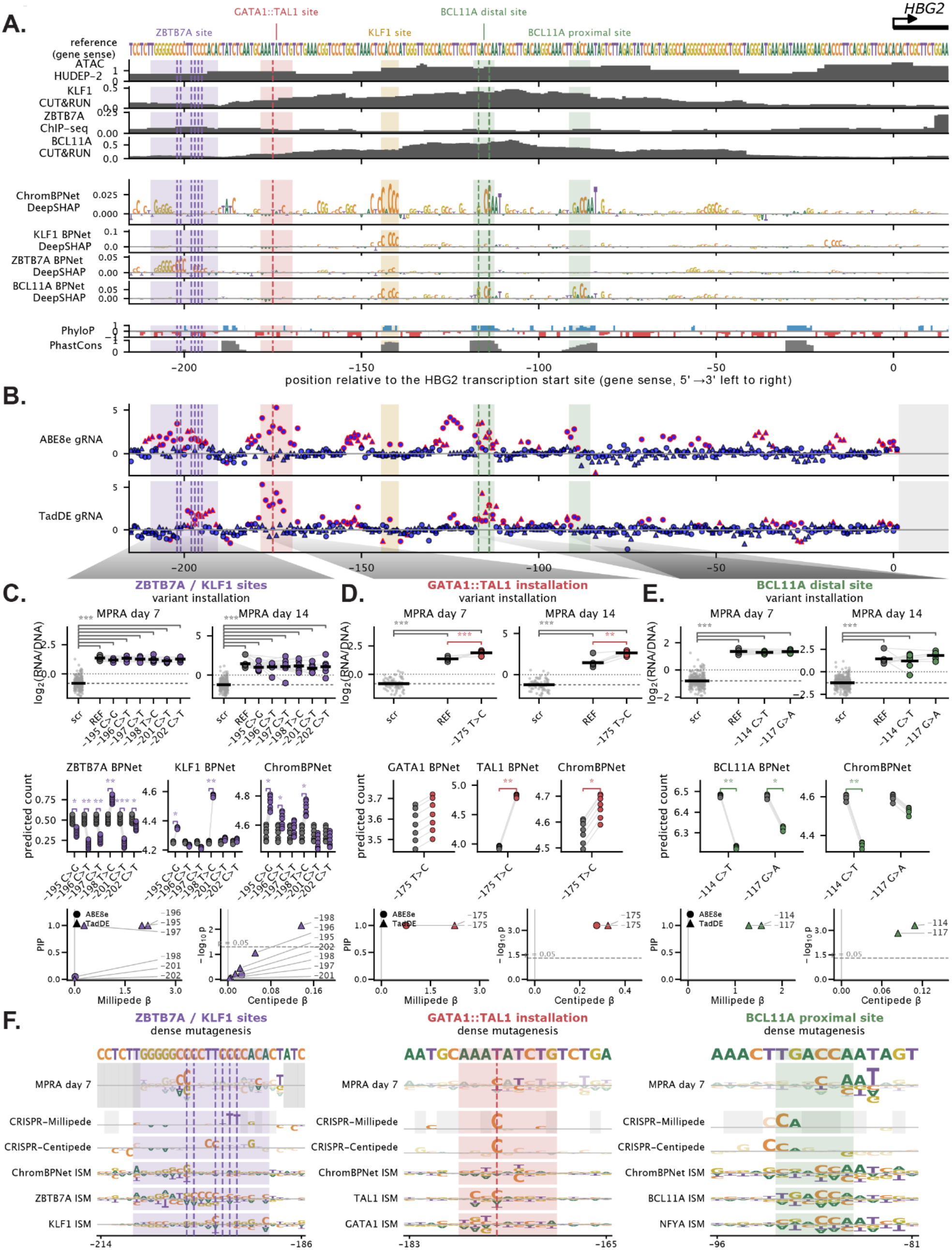
Multi-modal dissection of the nondeletional HPFH variants at the *HBG1/HBG2* promoter. Positions are relative to the *HBG2* transcription start site (chr11:5,254,781, GRCh38) in gene sense, 5’->3’ left to right. Shaded bands mark the ZBTB7A, GATA1::TAL1, KLF1 and *BCL11A* distal and proximal sites and repeat in every panel; dashed lines mark every variant. BPNet predictions are read from the fold that holds chr11 out; the single ChromBPNet fold has chr11 in training, so its predictions are in-sample. (A) *HBG2* gene model, site labels, reference sequence and coverage, CPM-normalised, in HUDEP-2 cells. DeepSHAP contributions over the same axis, from the count head of BPNet models trained on the matching CUT&RUN or ChIP-seq and of ChromBPNet trained on HUDEP-2 ATAC-seq; letter height is the reference base’s contribution to the predicted signal. PhyloP and PhastCons conservation over the same axis. (B) Base-editing screen gRNA enrichment, one row per editor. Each point is one standard sgRNA at its predicted edit site (igRNAs are not shown) and y is the MAGeCK log2 fold change between the HbF-high and HbF-low sorted populations, with a red outline at FDR <= 0.05. Grey vertical bands mark positions with no retained sgRNA edit site. (C-E) Variant installation at the ZBTB7A / KLF1 sites (C), the GATA1::TAL1 installation site c.-175T>C (D) and the *BCL11A* distal site, c.-114C>T and c.-117G>A (E). Top, lentiMPRA activity of 150 nt elements at day 7 and day 14 post-transduction, n = 6 biological replicates, with the library’s scrambled elements at the scr tick. Brackets from scr are a prediction-interval t of the element mean against the library-wide scrambled control set (n = 301 elements); brackets between the reference and a variant are mpralm’s replicate-blocked allelic contrast. Middle, predicted count head for the reference and alternate allele, one panel per model, each element scored in its native 2,114 bp genomic context, and asterisks are a two-sided empirical p against a dinucleotide-shuffle null. Bottom, CRISPR-Millipede beta against posterior inclusion probability, and CRISPR-Centipede beta against -log10 permutation p with the p = 0.05 rule drawn. (F) Dense mutagenesis at the ZBTB7A / KLF1 sites, the GATA1::TAL1 installation site and the *BCL11A* proximal site, drawn as sequence logos over the reference. In the CRISPR-Millipede (target amplicon) and CRISPR-Centipede (gRNA sensor) rows the letter drawn is the reference base and its height is the beta coefficient of the base edit installed at that position, so an upward letter means that editing that base raises HbF. Each editor admits one alternate per reference base (A>G for ABE8e-SpRY, A>G or C>T for TadDE-SpRY), and where both editors score a position the larger beta is shown. The MPRA row is the day 7 saturation mutagenesis, plotted on the same mean-centered convention as the ISM rows below it: each tested alternative variant carries its log2 fold change against the unmutagenised element and the reference letter carries minus their sum, so the four bases sum to zero. ISM rows substitute every base to each of its three alternates and mean-center the four scores the same way, for ChromBPNet and for the factor named on each row. Grey shading means not measurable at all: for CRISPR-Millipede, below the 0.2% pre-sort editing frequency at which a variant enters the fit; for CRISPR-Centipede, below the 1% sensor editing threshold; for MPRA, a position the library never tested.

The −175T>C allele increased reporter activity at days 7 and 14, increased predicted TAL1 signal, and showed positive variant estimates in both editing models (Figure 3E–H). BPNet and ChromBPNet report predicted binding or accessibility, so their outputs are aligned with the reporter and endogenous measurements^8,30–32^.

To resolve whether the −175T>C E-box acted independently of its neighboring GATA1 core, we tested the same series of single-base substitutions in the GATA1 region on matched −175T and −175C reporter backgrounds. The −175C element was more active at both time points. Disrupting the GATA1 core reduced activity in both backgrounds toward a similar baseline, despite retention of the E-box in −175C constructs. TAL1 BPNet showed a corresponding loss of predicted TAL1 signal when the GATA1 core was disrupted. The experiment shows that an intact GATA1 core is required for the full reporter response and supports a model of cooperative occupancy^33–36^.

The pooled base-editing screen identified enriched guides and variants at the distal BCL11A site. ABE8e CRISPR-Millipede assigned high posterior inclusion probabilities to −116A>G and −113A>G. The ABE8e sensor model resolved an effect of −113A>G when conditioned on −116A>G. GATA1 BPNet predicted a gain of GATA1 signal with −113A>G and a loss of that gain in the presence of adjacent bystander substitutions. These patterns are consistent with earlier evidence that −113A>G can create a GATA1 site^37^.

In an arrayed validation of sg416 targeting the distal BCL11A binding motif, TadDE-SpRY induced substantially greater *HBG2* reporter expression than ABE8e-SpRY (Supplementary Figure 2A). Despite comparable editing efficiencies at −113A>G, the two editors generated distinct substitution profiles at the endogenous target site (Supplementary Figure 2B). Notably, TadDE-SpRY additionally introduced −114C>T, which in combination with −113A>G converts the noncanonical CGATA motif into a canonical TGATA motif, potentially conferring stronger transcriptional activation in this sequence context, although CGATA can be as potent as canonical WGATA motifs in other sequence contexts (Figure 4). Furthermore, the broader nucleotide conversion spectrum of TadDE-SpRY enabled additional substitutions within the BCL11A binding motif, potentially resulting in more effective relief of BCL11A-mediated repression.

**Figure 4.**
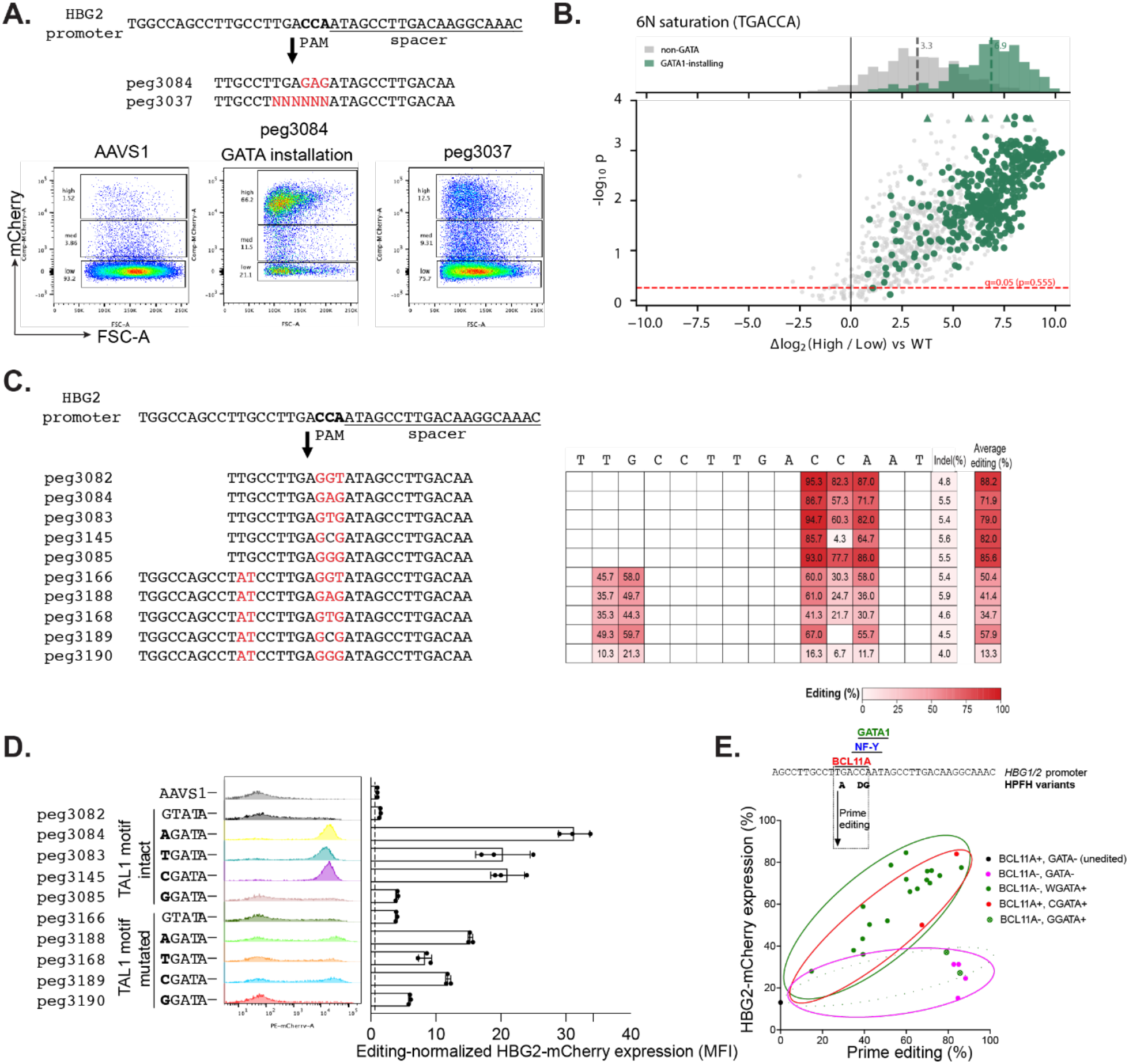
Prime-editing saturation mutagenesis of the BCL11A distal motif in the *HBG2* promoter. (A) Library design and reporter response. Top, the *HBG2* promoter target site with the PAM and pegRNA spacer indicated, and the two pegRNAs used: peg3084, installing the GATA-containing GAG allele, and peg3037, installing all six-nucleotide alleles (NNNNNN) in place of the reference TGACCA. Bottom, mCherry against forward scatter in HUDEP-2 *HBG2*-2A-mCherry reporter cells 14 days after transduction with the AAVS1 control, peg3084, or the peg3037 6N library, with the percentage of cells in the low, medium and high gates annotated. (B) Variant-EFFECTS analysis of the 6N saturation library. Each point is one allele, plotted as the change in log2(HbF-high / HbF-low) relative to the wild-type allele against -log10 p; alleles installing a GATA1 core are coloured and all others are grey, with the q = 0.05 threshold drawn. Marginal histograms give the distribution of effect sizes for each class, with medians annotated (3.3 for non-GATA and 6.9 for GATA1-installing alleles). (C) Arrayed pegRNA designs and editing. Left, the ten pegRNAs tested individually: five installing GTATA, AGATA, TGATA, CGATA or GGATA with the upstream TAL1 half E-box intact (peg3082, peg3084, peg3083, peg3145, peg3085) and five installing the same alleles with the TAL1 motif mutated (peg3166, peg3188, peg3168, peg3189, peg3190); edited bases are in red. Right, per-position editing efficiency at the endogenous target, indel frequency and average editing efficiency for each pegRNA, quantified by Sanger sequencing. (D) Reporter response of the arrayed pegRNAs. Left, mCherry fluorescence distributions; right, *HBG2*-mCherry mean fluorescence intensity normalised to editing efficiency, with individual replicates overlaid. (F) Genotype-resolved relationship between prime editing and reporter expression. *HBG2*-mCherry expression against prime-editing efficiency for each arrayed sample, coloured by the genotype installed at the BCL11A distal motif: unedited (BCL11A motif intact, no GATA), BCL11A-disrupted without GATA, BCL11A-disrupted with a WGATA core, BCL11A-intact with a CGATA core, and BCL11A-disrupted with a GGATA core. The schematic above marks the GATA1, NF-Y and BCL11A sites and the positions altered by prime editing.

Together, these findings suggest that the enhanced HbF induction achieved by TadDE-SpRY may arise from the combined effects of more extensive disruption of the BCL11A binding motif and installation of a more potent GATA1 recognition motif, highlighting the potential advantages of dual base editing over adenine base editing for therapeutic HbF induction.

### Prime editing saturation mutagenesis of the distal BCL11A binding motif reveals optimized strategies for HbF induction

We conducted endogenous prime editing saturation mutagenesis of the *HBG2* promoter using a randomized six-base library designed to systematically introduce sequence variation within the distal BCL11A binding motif (Figure 4A). Cells were sorted by FACS into mCherry-low, mCherry-medium, and mCherry-high populations, followed by amplicon sequencing. Variant-EFFECTS analysis^38^ of the randomized six-base library revealed a median reference-relative enrichment of 6.9 for GATA1-installing alleles, compared with 3.3 for other alleles (Figure 4B). The GATA1-installing group included alleles carrying the −113 GATA1-installing substitution or an intact GATA core motif.

Notably, we identified a TG dinucleotide upstream of the newly installed GATA1 motif that, together with the GATA1 motif, formed a potential composite TAL1::GATA1 binding motif (TGN₇WGATA). To investigate the functional contribution of the adjacent TAL1 half E-box, we designed pegRNAs to install the GATA1 motif while either preserving or disrupting the TAL1 half E-box. Despite comparable editing efficiencies across pegRNAs (Figure 4C), disruption of the TAL1 half E-box substantially impaired *HBG2* reporter induction, indicating that the activity of the newly installed GATA1 motif depends on the integrity of the adjacent TAL1 half E-box (Figure 4D). Interestingly, we also found that the noncanonical CGATA motif was comparably potent to the canonical WGATA motif in inducing *HBG2* expression, a finding further supported by arrayed prime editing experiments (Figure 4E).

Across a range of editing efficiencies in arrayed prime editing assays, alleles that simultaneously disrupted the BCL11A binding motif and created a GATA1 binding motif generally exhibited greater *HBG2* reporter induction than alleles that disrupted BCL11A binding without installing an activator motif (Figure 4E). Together, these findings demonstrate that the endogenous *HBG2* promoter supports multiple routes to transcriptional activation and highlight the potential to achieve enhanced *HBG2* induction by coupling relief of BCL11A-mediated repression with the creation of a composite TAL1::GATA1 activator motif.

### Optimized prime editing strategies achieve therapeutically relevant HbF induction in primary human CD34+ HSPCs

To evaluate the therapeutic potential of the optimized prime editing strategies identified through saturation mutagenesis, we tested two lead designs, N7 (peg3087) and N8 (peg3138), both of which install a TGATA motif within the distal BCL11A binding site, in primary human CD34⁺ hematopoietic stem and progenitor cells (HSPCs) via PE2 or PE3 strategies (Figure 5A). Following erythroid differentiation, we observed editing efficiencies ranging from 20.8% to 71.8% across the two pegRNA designs in bulk erythroid populations. High-performance liquid chromatography (HPLC) revealed robust HbF induction, with HbF levels ranging from 37.4% to 62.3%, compared with 11.7% in control cells (Figure 5B-C). These results demonstrate that the optimized promoter editing strategies identified in the HUDEP-2 reporter system can be effectively translated to primary human HSPCs, resulting in substantial HbF induction.

**Figure 5.**
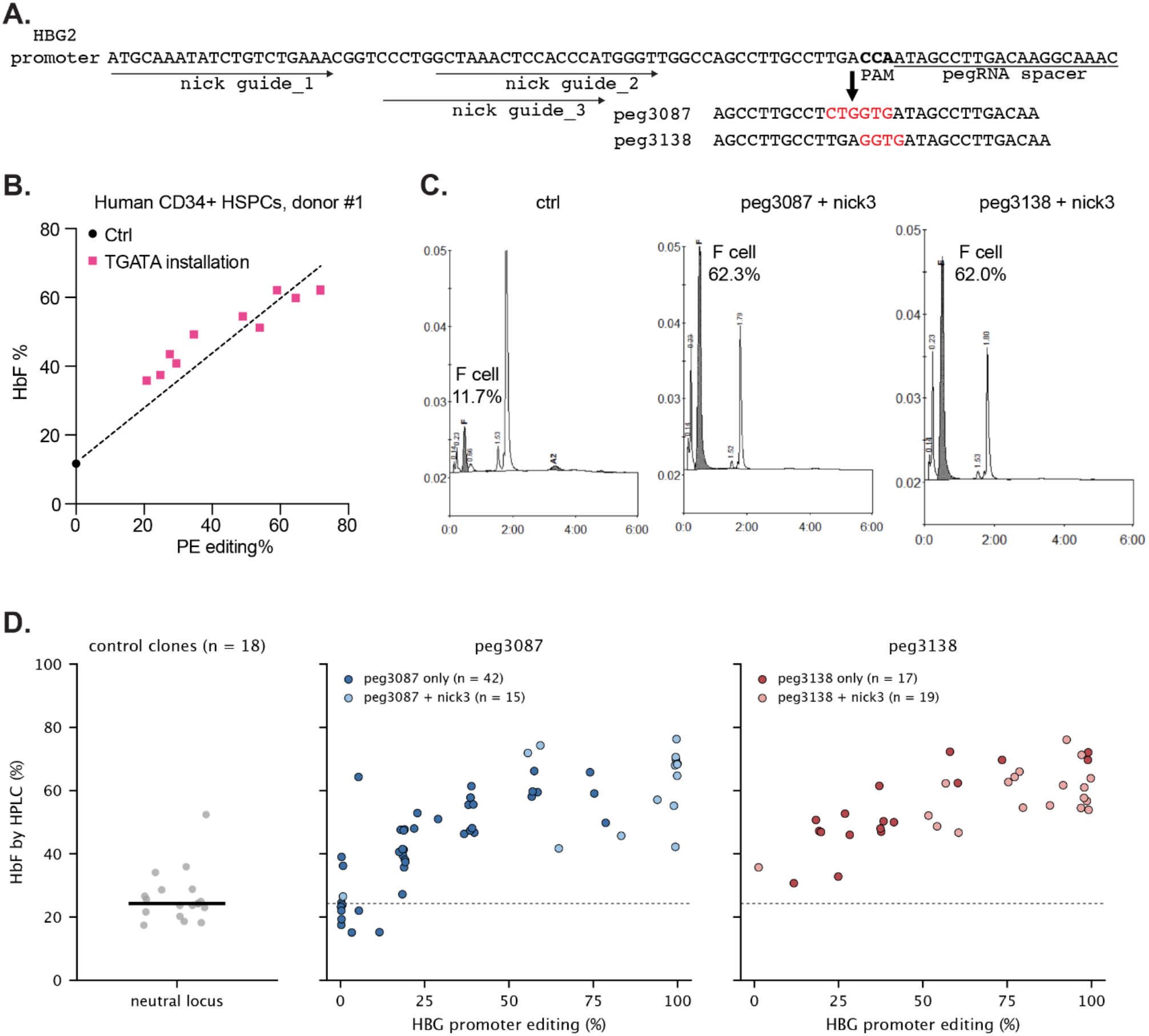
Prime-editing validation of optimal *BCL11A*-distal HbF-inducing strategies (peg3087, peg3138) in primary CD34+ HSPCs. Arrayed prime-editing of the optimal N7 (peg3087) and N8 (peg3138) TGATA-installing strategies in primary human CD34+ hematopoietic stem/progenitor cells (HSPCs), differentiated toward the erythroid lineage, and quantified for editing efficiency and fetal hemoglobin (HbF) induction. (A) Target sequence and pegRNA designs for the N7 and N8 TGATA installations, with the indicated nick-guide sites. (B) Relationship between endogenous prime editing and HbF abundance in bulk erythroid cells differentiated from primary CD34+ HSPCs from donor 1. (C) Representative HPLC chromatograms for the control and the indicated pegRNA plus nick-guide conditions. Percentages are HbF fractions from HPLC. (D) Single-cell-clone analysis showing per-clone editing efficiency and HPLC-measured HbF for the two pegRNA conditions and neutral locus controls.

To determine whether nicking the non-edited strand could enhance prime editing efficiency in primary HSPCs, we compared PE2 and PE3 using both pegRNA designs. Oxford Nanopore amplicon sequencing revealed that the addition of nick3 increased the frequency of the intended edited allele from 27.54% to 54.74% for peg3087 and from 29.49% to 56.77% for peg3138 (Supplementary Figure 3). However, this approximately twofold improvement in editing efficiency was accompanied by increased allelic heterogeneity, including numerous low-frequency products harboring additional substitutions, insertions, or deletions, highlighting a trade-off between editing efficiency and product purity.

Analysis of single-cell-derived clones from two highly edited populations, peg3087-n3 and peg3138-n3, revealed a dose-dependent relationship between promoter editing and HbF induction. Clones were stratified into five groups with editing frequencies of approximately 0%, 20%, 40%, 60%, and 80–100%, consistent with zero, one, two, three, and four edited *HBG1/HBG2* promoter alleles, respectively. The corresponding mean HbF levels were approximately 20%, 40%, 55%, 60%, and 65% (Figure 5D). Notably, even clones carrying a single edited *HBG1* or *HBG2* promoter allele exhibited HbF levels exceeding 30%.

Together, these results demonstrate that optimized prime editing strategies derived from our high-resolution, integrative functional genomics framework can achieve robust HbF induction in primary human erythroid cells, exceeding HbF levels associated with therapeutic benefit in patients with sickle cell disease^39,40^, even at modest allelic editing frequencies.

## Discussion

Our findings connect variant-resolution screening to the regulatory sequence features that determine γ-globin expression. Dense endogenous base editing recovered known HPFH sites. CRISPR-Millipede separated variant effects from the enrichment of whole edited alleles, while CRISPR-Centipede estimated variant effects from information carried by guide cassettes. The sensor is useful at scale in that it is not limited by the efficiency to sequence a given endogenous locus, while direct allele measurements remain important where the phenotype depends on differential editing profiles between sensor and endogenous locus or interactions between adjacent changes.

At −175, we found that the E-box formed by the HPFH allele increased reporter activity most strongly when the GATA1 core remained intact. LentiMPRA recapitulated this activator gain and supported a direct comparison of defined alleles on matched backgrounds. At the ZBTB7A and BCL11A repressor sites, the reporter captured less of the phenotype than endogenous editing. Factor-specific models offered mechanistic interpretations in each case, but occupancy in edited chromatin was inferred rather than measured directly. The complementary assays were most informative when they defined which mechanisms required native chromatin and which were retained by a short reporter fragment.

At the distal BCL11A motif, endogenous prime editing revealed a consistent advantage for many alleles that combined alteration of the repressor motif with GATA1 motif gain, consistent with recent reports^23,37^. The reporter-normalized comparisons with TAL1-disrupted alleles suggested a role for the neighboring half E-box, although editing efficiency differed between several conditions. Competition with KLF1 or NF-Y and local methylation may also contribute to the phenotype. These mechanisms can be addressed with allele-specific occupancy measurements and matched editing backgrounds^8,18,23,41–43^.

The primary-cell data support continued evaluation of the tested promoter configurations. Limitations include the substitution spectrum of the base editors, incomplete coverage of rare alleles in pooled prime editing, regional differences between sensor and endogenous editing, and the use of a transformed erythroid reporter model for discovery. In addition, bulk in vitro HbF and HBG2 reporter fluorescence cannot establish long-term cell fitness, engraftment or clinical benefit. The nicking comparison illustrates why intended product frequency and the full distribution of edited alleles both matter when evaluating a candidate.

Together, our study establishes an integrative functional genomics framework for dissecting the cis-regulatory architecture of the γ-globin promoters at nucleotide resolution. By combining endogenous and sensor-based variant effect measurements with complementary experimental and computational approaches, we distinguish regulatory mechanisms underlying HbF induction and identify optimized promoter configurations that couple relief of transcriptional repression with gain of transcriptional activation. The robust HbF induction achieved in primary human erythroid cells highlights the therapeutic potential of these strategies. More broadly, our findings illustrate how systematic functional interrogation of noncoding regulatory sequences can inform mechanistic understanding and rational design of precise genome editing strategies for human diseases.

## Methods

### Cell culture and erythroid differentiation

HUDEP-2 cells carrying an HBG2-2A-mCherry reporter were maintained and differentiated using established HUDEP culture procedures^44^. Cells were expanded in StemSpan SFEM II (STEMCELL Technologies, cat# 09605) supplemented with 2% penicillin–streptomycin (Life Technologies, cat# 15140122), 50 ng/mL stem cell factor (SCF; CellGenix, cat# 1418-050), 1 μg/mL doxycycline (Sigma), 1 μM dexamethasone (Sigma), and 3 IU/mL erythropoietin (EPO; Epogen, Amgen, NDC 55513-144-10). For erythroid differentiation, cells were transferred to erythroid differentiation medium II (EDM-II), comprising Iscove’s modified Dulbecco’s medium (IMDM; Gibco, cat# 12440061), 2% penicillin–streptomycin, 330 μg/mL holo-human transferrin (Sigma-Aldrich, cat# T0665-1G), 10 μg/mL recombinant human insulin (Sigma-Aldrich, cat# I9278-5ML), 2 IU/mL heparin (Sigma-Aldrich, cat# H3149-250KU), 3 IU/mL EPO, 100 ng/mL SCF, and 1 μg/mL doxycycline. For pooled base-editing screens, cells were maintained in EDM-II for 14 days after sgRNA transduction to permit editing and development of the fetal-hemoglobin reporter phenotype. Cell density was maintained at 0.2–0.8 × 10⁶ cells/mL during expansion and 0.5–2 × 10⁶ cells/mL during differentiation. All cultures were maintained at 37 °C in a humidified incubator with 5% CO₂.

### Generation of stable base-editor cell lines

The HBG2-2A-mCherry HUDEP-2 reporter line was transduced with lentiviral constructs encoding SFFV-driven ABE8e-SpRY-2A-blasticidin or TadDE-SpRY-2A-blasticidin. Transduced cells were selected with 10 μg/mL blasticidin S hydrochloride (Thermo Fisher Scientific, cat# A1113903) for 7–14 days and expanded as stable populations. Editor expression was assessed by western blotting, and editing activity was benchmarked at the AAVS1 and sg1620 target sites. To limit lentiviral transgene silencing and improve TadDE-SpRY activity, TASOR was disrupted biallelically in the TadDE-SpRY reporter background using CRISPR–Cas9 and the guide sequence 5’-CTCGTGGCTGAGGCTCTGGG-3’. Biallelic TASOR disruption was verified by targeted amplicon sequencing. The SpRY and base-editor constructs are described in prior work^11,15,16^.

### Guide library cloning and quality control

Library oligonucleotides were synthesized as a pooled preparation by Twist Bioscience, PCR-amplified with primers containing vector-compatible overlaps, and cloned into BsmBI-digested pHKO9-3×BsmBI by Gibson assembly. Transformations were performed at a scale sufficient to preserve at least 1,000-fold representation of every designed construct. Plasmid libraries were purified using NucleoBond Xtra Maxi Columns for transfection-grade plasmid DNA (Macherey-Nagel, cat# 740414.10S) and library composition and representation were assessed by next-generation sequencing before virus production. Individual guides used for validation were cloned into the same or a matched lentiviral backbone by Gibson or Golden Gate assembly and verified by Sanger sequencing. The libraries included guide-linked, target-mimicking sensors and imperfect guide variants^17,24^.

### Pooled base-editing saturation mutagenesis screens

ABE8e-SpRY- or TadDE-SpRY-expressing HBG2-2A-mCherry HUDEP-2 cells were transduced with the corresponding sgRNA libraries at the indicated multiplicities of infection. Each screen was performed in three independent biological replicates. At every stage, cultures were maintained at ≥1,000-fold representation relative to the number of library constructs. Transduced cells were cultured in expansion medium for 24 h and then transferred to EDM-II containing puromycin (Sigma-Aldrich, cat# P8833-25MG) for 14 days of differentiation. An aliquot collected before sorting served as the presort population. Cells were then separated into HBG2-mCherry-low, -medium, and -high fractions by fluorescence-activated cell sorting (FACS). AAVS1-targeting guides and sg1620 were used to establish the negative- and positive-control fluorescence distributions, respectively, and to define sorting gates. Sufficient cells were recovered from each fraction to maintain ≥1,000-fold library coverage.

### Flow cytometry and fluorescence activated cell sorting

Live cells were identified by forward- and side-scatter profiles, followed by doublet exclusion using sequential area-versus-height gates. Nonviable cells were excluded with DAPI. HBG2 reporter activity was measured by mCherry fluorescence on a BD FACSAria cell sorter (BD Biosciences), using excitation with a 561-nm laser and emission collected through a 610/20-nm band-pass filter. For pooled screens, the low, medium, and high gates were defined from the AAVS1 and sg1620 control distributions and applied consistently across biological replicates within an experiment. For arrayed validation, both the percentage of mCherry-positive cells and mCherry mean fluorescence intensity were recorded. Data were analyzed using FlowJo v10.8.1 (BD Biosciences).

### Genomic DNA isolation and amplicon library preparation

Genomic DNA was isolated from presort and sorted cell populations using the DNeasy Blood & Tissue Kit (Qiagen, cat# 69506). For each sample, extracted DNA was divided between two experimental readouts. The first PCR amplified the integrated guide–sensor cassette to measure guide abundance and sensor editing, whereas the second PCR amplified the corresponding endogenous genomic target interval to quantify edited alleles. Input DNA and PCR reaction numbers were scaled to preserve library representation. Indexed sequencing libraries were generated by a two-step PCR procedure using locus-specific primers followed by addition of Illumina adapters and sample indexes. Amplicons were purified using AMPure XP beads (Beckman Coulter, cat# A63880), quantified using the Qubit dsDNA High Sensitivity Assay Kit (Thermo Fisher Scientific, cat# Q32854), pooled at equimolar concentrations, and sequenced with paired-end reads on an Illumina NovaSeq X.

### Lentiviral massively parallel reporter assay

A lentiviral massively parallel reporter assay was used to test reference and variant regulatory elements in an episomal-independent, ex-situ context. The library comprised 150-nt candidate elements of tested alleles and scrambled negative controls. Each element was positioned downstream of a minimal promoter driving a reporter transcript and linked to an element-specific barcode. Library oligonucleotides were synthesized, cloned into the lentiMPRA backbone by Gibson assembly, and sequence-verified before virus production. HUDEP-2 cells were transduced at an MOI of 0.3 while maintaining ≥1,000-fold representation per element–barcode pair. Cells were collected 7 and 14 days after transduction in six biological replicates. Total RNA was isolated using an RNeasy kit (Qiagen; Mini, cat# 74136, or Micro, cat# 74034, according to input), treated with DNase and converted to cDNA. Barcode regions were amplified from matched cDNA, indexed, purified, pooled, and sequenced on an Illumina platform.

### Pooled prime-editing mutagenesis in HUDEP-2 cells

One pooled prime-editing library was used to interrogate the distal BCL11A motif in the *HBG2* promoter. The 6N saturation library replaced the reference TGACCA sequence with all designed six-nucleotide alleles. Prime-editor-expressing HBG2-2A-mCherry HUDEP-2 cells were transduced with pegRNA libraries. Fourteen days after pegRNA transduction, cells were collected before sorting or separated into HBG2-mCherry-low, -medium and -high populations. Endogenous *HBG2* promoter alleles were amplified from genomic DNA isolated using the DNeasy Blood & Tissue Kit (Qiagen, cat# 69506) and analyzed by paired-end amplicon sequencing. Three independent biological replicates were performed.

### Arrayed prime-editing validation in HUDEP-2 cells

HUDEP-2 reporter cells expressing SFFV-PEmax-La were transduced with individual lentiviral pegRNAs. At day 7 or 14 after transduction, HBG2-mCherry distributions and mean fluorescence intensity were measured by flow cytometry. Editing efficiency and indel frequency at the endogenous *HBG2* promoter were quantified by Sanger or Oxford Nanopore sequencing, as indicated.

### Primary human CD34+ HSPCs culture and erythroid differentiation

Cryopreserved human CD34-positive hematopoietic stem and progenitor cells (HSPCs) from mobilized peripheral blood of deidentified healthy donors were obtained from the Fred Hutchinson Cancer Center (Seattle, WA). After thawing, HSPCs were cultured in Stem Cell Growth Medium (SCGM; CellGenix, cat# 20806-0500) supplemented with 100 ng/mL thrombopoietin (CellGenix, cat# 1417-050), 100 ng/mL SCF (CellGenix, cat# 1418-050), and 100 ng/mL FLT3 ligand (CellGenix, cat# 1415-050). Cells were electroporated immediately or 24-48 h after thawing, as indicated. Twenty-four hours after electroporation, cells were transferred to a three-phase erythroid differentiation protocol. Basal erythroid differentiation medium consisted of IMDM (Gibco, cat# 12440061), 330 μg/mL holo-human transferrin (Sigma-Aldrich, cat# T0665-1G), 10 μg/mL recombinant human insulin (Sigma-Aldrich, cat# I9278-5ML), 2 IU/mL heparin (Sigma-Aldrich, cat# H3149-250KU), 5% human solvent/detergent-treated pooled AB plasma (Rhode Island Blood Center), and 3 IU/mL EPO (Epogen, Amgen, NDC 55513-144-10). During days 0–7, cells were cultured in EDM-1, consisting of basal medium supplemented with 1 μM hydrocortisone (Sigma-Aldrich, cat# H0135-1MG), 100 ng/mL SCF, and 5 ng/mL human interleukin-3 (PeproTech, cat# 200-03).

During days 7–11, cells were cultured in EDM-2, consisting of basal medium supplemented with 100 ng/mL SCF. During days 11–18, cells were cultured in EDM-3 (basal medium without additional cytokines). Cells were harvested on day 18 for editing and hemoglobin analyses. The two lead designs, peg3087 and peg3138, were delivered with or without a second-strand nicking guide. Oxford Nanopore amplicon sequencing was used to quantify the intended allele and additional editing products in these conditions.

### Derivation and analysis of single cell clones

Twenty-four hours after prime editing with peg3087 or peg3138, viable CD34-positive HSPCs were single-cell sorted into 96-well round-bottom plates (Thermo Fisher Scientific, cat# 3799) containing 150 μL EDM-1 per well, at one cell per well. On differentiation day 7, wells containing visible colonies were transferred to 250–500 μL EDM-2. Four days later (day 11), cells were transferred to EDM-3 at 1 × 10⁶ cells/mL and cultured for an additional 7 days. On day 18, each single-cell-derived clone was divided into matched aliquots for genotypic and phenotypic analyses. Editing at *HBG1* and *HBG2* promoters were quantified by targeted next-generation amplicon sequencing, and HbF levels were measured by high-performance liquid chromatography.

### Hemoglobin analysis by high performance liquid chromatography (HPLC)

Differentiated erythroid cells were pelleted and washed once with phosphate-buffered saline to remove residual plasma and serum proteins. Cell pellets were resuspended in Hemolysate Reagent (Helena Laboratories, cat# 5125) to achieve a minimum cell-equivalent concentration of 2 × 10⁵ cells/μL. Samples were vortexed and incubated at room temperature for 10 min, with vortexing every 2–3 min. Lysates were centrifuged at maximum speed in a benchtop microcentrifuge for 5 min. The clarified supernatants were maintained on ice and stored at −80 °C in 20-μL aliquots until HPLC analysis. If a substantial red pellet remained after centrifugation, the pellet was subjected to an additional round of lysis before supernatant collection. HbF was calculated as the integrated fetal-hemoglobin peak area divided by the total area of the quantified hemoglobin peaks and reported as a percentage.

### Guide mapping

As PAM-flexible base editors can self-edit the integrated protospacer sequences exact matching reduces apparent read counts in proportion to editing efficiency. sgRNA abundance was therefore quantified with *CRISPR-Correct* (crispr-ambiguous-mapping, version 0.0.142), which maps each observed sequence to the library guide of minimum per-base Hamming distance. Each read was matched against the guide-library whitelist using four components: the protospacer (read 1; Hamming distance <= 7), the surrogate (sensor) sequence (read 2, reverse-complemented; Hamming distance <= 10), the library barcode (parsed from the read 1 header, reverse-complemented; Hamming distance <= 2), and an 8-nucleotide unique molecular identifier (UMI; the i7 index parsed from the read header) for PCR-duplicate removal. Reads matching a single whitelist guide across the protospacer, surrogate, and barcode components were counted once, and counts were collapsed by UMI. Reads matching more than one whitelist guide were retained under the ambiguous-accepted strategy, and per-guide counts were taken from the UMI-collapsed, ambiguous-accepted counterseries. Mapping was performed with the get_whitelist_reporter_counts_from_umitools_output interface using the following parameters:

`crispr_ambiguous_mapping.mapping.get_whitelist_reporter_counts_from_umitools_output(`

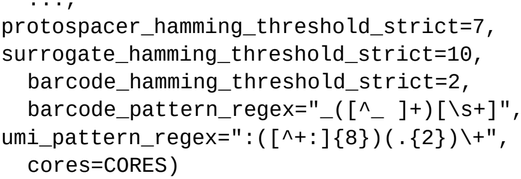

### Guide enrichment analysis with MAGeCK

Functional gRNA enrichment was quantified with *MAGeCK*^26^ (version 0.5.9.5) using the robust rank aggregation test (mageck test), comparing the HbF-high (treatment) against the HbF-low (control) sorted populations for each region and editor. Counts were normalized with control-guide normalization (--norm-method control) using the non-targeting and safe-targeting guides as negative controls (151 control guides). Biological replicates were drawn from the high-MOI and, where available, low-MOI transductions. Guides with a false discovery rate <= 0.1 were considered significant, and the per-guide log2 fold change reported by *MAGeCK* (HbF-high versus HbF-low, control-normalized) was used for downstream visualization.

### CRISPR-Millipede analyses of endogenous alleles

The *CRISPR-Millipede* pipeline consists of five steps taking the demultiplexed FASTQs from amplicon-sequencing of the endogenous alleles as input. The endogenous allele modeling framework is described in prior work^14^.

#### 1. CRISPResso2

The paired-end FASTQs were quality-controlled with *FastQC* (version 0.12.0) and *MultiQC* (version 1.15), then merged, aligned, and quantified into edited-allele frequency tables with *CRISPResso2*^45^ (version 2.1.3) in base-editor mode, run per region with the following command:

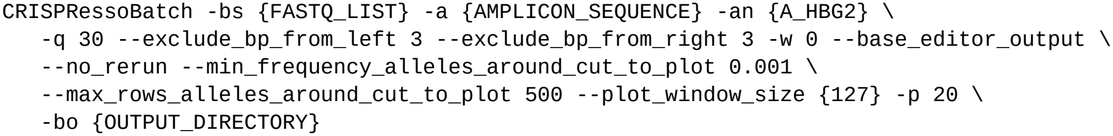

The reference amplicon were 298 bp with per-region plotting windows of 127 bp; the run additionally used --min_paired_end_reads_overlap 1. Samples comprised the HbF-high, HbF-low, HbF-medium, and presort populations together with an unedited mock control, across three biological replicates and two MOI conditions.

#### 2. Processing and encoding of alleles

The *CRISPResso2* allele frequency tables were encoded with the *CRISPR-Millipede* package (version 0.1.172) into a feature indicator matrix containing one column for every possible REF>ALT variant across the amplicon and one row for every unique allele. All four canonical base-editing substitution classes (A>G, T>C, C>T, and G>A) were encoded for both the ABE8e and TadDE screens. No positions were trimmed from the amplicon ends, and denoised low-confidence allele calls were removed during encoding.

#### 3. Per-variant modelling of encoded alleles

The encoding matrices were passed into the millipede Bayesian variable-selection engine (version 0.1.7, a PyTorch-based package) to infer beta coefficients and posterior inclusion probabilities (PIP) for each variant. Alleles were retained if they had at least one read in both the HbF-high and HbF-low populations in at least one replicate. The model was fit using the sigma-scaled normal-likelihood variable selector (NormalLikelihoodVariableSelector). The continuous response for each allele was computed from its HbF-high and HbF-low read counts normalized to the unedited (wild-type) allele, with the matched presort sample included as an offset (offset pseudocount 1). To account for the higher variance of the response at low read counts, a per-allele sigma-scale factor was applied using a two-dimensional decay function whose parameters were estimated for each model from the empirical relationship between binned read counts and response standard deviation, so that alleles with lower read counts receive a larger relative standard deviation. Replicates were modelled jointly by including replicate-indicator intercept covariates. Variant inclusion was governed by a Bernoulli prior, the coefficients by normal priors, and the overall noise scale by an inverse-Gamma prior. The posterior was sampled by MCMC with 5,000 iterations and a 500-iteration burn-in. Models were fit for each editor (ABE8e, TadDE, and a joint ABE8e-plus-TadDE model), both without and with pairwise interaction terms; when interaction terms were included, co-edited variant pairs were selected using a per-model dynamic co-editing-frequency threshold (default 0.1).

#### 4. DESeq2 analysis of endogenous alleles

The *CRISPR-Millipede* encoding matrix and a design matrix describing each sample’s replicate and sorted population were passed into *DESeq2*^46^ to compute the differential enrichment of each allele between the HbF-high and HbF-low populations. Allele counts were normalized for library size using the unedited (wild-type) allele as the sole control gene, so that a log2 fold change of 0 corresponds to the unedited allele. Differential testing used the Wald test, P-values were adjusted with the Benjamini-Hochberg procedure, and unshrunken log2 fold changes were reported. The *DESeq2* baseMean was recorded for each allele. Alleles with an adjusted P-value <= 0.1 were considered significant. Position-level enrichment summaries were weighted by each allele’s *DESeq2* baseMean.

#### 5. Plotting

*CRISPR-Millipede* board plots and effect-size logo tracks were generated with functions in the *CRISPR-Millipede* package, and sequence logos were rendered with *Logomaker*^47^.

### *CRISPR-Centipede* analyses of gRNA surrogate alleles

*CRISPR-Centipede* (Python package crispr-centipede, version 1.0.0) infers per-variant enrichment scores from the gRNA-integrant sequencing alone. Each gRNA construct carries a target-mimicking surrogate sequence adjacent to the protospacer, and base-editing of the surrogate was used as a proxy for the CRISPR-introduced edits at the endogenous site. *CRISPR-Centipede* regresses the per-gRNA phenotypic enrichment on the per-gRNA surrogate editing pattern to estimate a coefficient and permutation P-value for each variant.

For each gRNA, the surrogate editing pattern was quantified from the *CRISPR-Correct* sensor mutation profiles of the presort samples as the read-weighted per-variant editing frequency, the fraction of that gRNA’s surrogate reads carrying each REF>ALT substitution within the surrogate window. Variant columns were restricted to each editor’s canonical substitution classes (A>G and T>C for ABE8e; A>G, T>C, C>T, and G>A for TadDE). The per-gRNA response was the log2 fold change of pooled HbF-high (H) versus HbF-low (L) integrant counts, log2((H + 1)/(L + 1)), with H and L summed across biological replicates. The HbF-high counts were rescaled by a single pooled normalization factor computed from the non-targeting and safe-targeting control gRNAs so that their pooled log2 fold change is zero; the control gRNAs set this scale only and were not included as observations.

A variant was retained as callable if its maximum surrogate editing frequency across gRNAs was at least 10%. The design matrix was the gRNA-by-variant surrogate editing-frequency matrix, with the response mean-centered and design columns standardized to unit variance. Per-variant coefficients were estimated by L2-regularized (ridge) regression (scikit-learn). The ridge penalty was selected per fit by leave-one-out generalized cross-validation over 25 log-spaced values from 0.1 to 1000. Both the standardized coefficient and its unstandardized form (rescaled to the log2 fold-change response scale) were recorded, and coefficient standard errors were estimated from 100 case-resampling bootstrap refits.

Significance was assessed by a label-permutation test. With the ridge penalty alpha held at the cross-validation-selected value, the fixed linear operator M = (X^T X + alpha I)^-1 X^T, where X is the standardized design matrix, was applied to B = 1,000 random permutations of the response to generate a null distribution of coefficients. The permutation P-value for each variant was (1 + m) / (B + 1), where m is the number of permutations with an absolute coefficient at least as large as the observed coefficient. Variants with a permutation P-value <= 0.05 were called hits, and the permutation P-value was used for hit thresholding and logo shading.

Pairwise interactions were modelled by augmenting the design matrix with product columns formed from the element-wise product of two variants’ per-gRNA surrogate editing frequencies. A variant pair was included only if the two variants’ edited-gRNA sets had a Jaccard index (intersection over union) of at least 0.1 and were co-edited by at least 5 gRNAs, with editing defined at greater than 5% surrogate editing. Conditional effects were computed as the sum of a variant’s main-effect and interaction coefficients, with a matched permutation P-value.

The complete *CRISPR-Centipede* model was a single whole-region ridge fit over all callable variants for each region and editor, using the PAM-flexible (-NNN, SpRY) surrogate readout and the full gRNA library including igRNAs.

### *Variant-EFFECTS* analysis of prime-editing allele enrichment

Per-allele HbF effect sizes for the two pooled prime-editing libraries were estimated with *Variant-EFFECTS*^38^, using the reference implementation (EngreitzLab, commit 4e2ed52), which fits a log-normal sort-seq model across all three HbF gates rather than contrasting a single pair of bins. The two libraries were analysed independently: the 6N saturating library, testing all 4,096 hexamers in place of the reference TGACCA at *HBG2* positions −118 to −113.

### Massively parallel reporter assay analysis

Barcode and element sequencing reads were assigned to library elements, collapsed to per-element counts, and tested for regulatory activity and for allele-specific activity. Analyses were run in R 4.5.3 with *mpra* 1.32.0 and *limma* 3.66.0.

#### 1. Barcode-element assignment

The plasmid library was sequenced paired-end, with the barcode read from the first 20 nt of read 1 and the element from read 2. Reads were retained only when the element fell within 190-210 nt of the expected length. Each barcode was assigned to the element supported by the largest number of its reads, accepting the assignment when that element accounted for at least half of the barcode’s reads or at least twice as many reads as the next most frequent element, and was supported by at least three reads. Barcodes whose remaining reads included an element more than 75 substitutions distant from the dominant one were discarded as likely chimeras, unless that distant element was supported by a single read.

#### 2. Element counts and activity ratios

Barcode counts were summed within each element. Each library was scaled to a common depth of 10^7^ and rounded, and per-element activity was computed as log_2_(RNA + 1) - log_2_(DNA + 1), where DNA is the summed count of the three plasmid replicates. This yielded activity values for 9,661 elements across six biological replicates at each of two timepoints.

#### 3. Element activity relative to scrambled controls

Each element was tested against the pooled distribution of scrambled control elements by a one-sided Welch t-test. Calibration on scrambled self-comparisons gave a genomic inflation factor of 0.54-0.88, and a false discovery rate was derived empirically from those same self-comparisons. A non-parametric criterion, exceeding the 90th percentile of the pooled scrambled replicate values, is reported alongside.

#### 4. Allele-specific activity

Alternate alleles were compared with their own reference allele using *mpralm*^48^, as a within-element contrast blocked on biological replicate. The model was fitted once across all analysis classes concatenated, so that empirical Bayes variance shrinkage is pooled across the library, and count normalisation was applied once within *mpralm*.

### *ChromBPNet* and *BPNet* sequence modelling

#### 1. Erythroid chromatin-accessibility models

*ChromBPNet*^19^ version 1.0.1 was trained on HUDEP-2 erythroid ATAC-seq in three biological replicates each, aligned to hg38 with the ENCODE ATAC-seq pipeline. Replicates were pooled per sample type, and training regions were taken as the union of the three relaxed per-replicate *MACS2*^49^ calls (p < 0.01, 300,000-peak cap), merged with *bedtools* 2.31.1, using the midpoint of each merged region as its summit and excluding regions within 1,057 bp of the ENCODE hg38 exclusion list (ENCFF356LFX)^50^. GC-matched background regions were drawn per fold at a 2:1 ratio with chrombpnet prep nonpeaks.

A Tn5 bias model was trained de novo for every sample type and fold rather than taken from a pre-trained model (bias threshold factor 0.5, 128 filters, 4 dilated layers, no jitter). Accessibility models were then trained in ATAC mode with automatic Tn5 shift: input window 2,114 bp, output window 1,000 bp, 512 filters, 8 dilated convolutional layers, max jitter 500, batch size 64, Adam learning rate 0.001, maximum 50 epochs with early stopping after 5 epochs without validation improvement, and negative sampling ratio 0.1. The counts loss weight was set automatically per sample (5.9-17.9), and regions with summed counts above the 99.99th percentile were discarded.

#### 2. ChIP-seq and CUT&RUN processing

Published data were reprocessed uniformly: BCL11A CUT&RUN (GSE104676)^7^, GATA1, TAL1 and KLF1 CUT&RUN (GSE136251)^51^, and ZBTB7A/LRF ChIP-seq (GSE74977)^27^.

CUT&RUN reads were trimmed with *trimmomatic*^52^ 0.41 (ILLUMINACLIP:TruSeq3-PE:2:15:4:4:true LEADING:20 TRAILING:20 SLIDINGWINDOW:4:15 MINLEN:25) followed by the *CUT&RUNTools* 2.0^53^ kseq 6-bp 3’ trim; ChIP-seq reads were used untrimmed, except for two-colour libraries carrying poly-G artefacts, which were processed with *fastp* 1.3.6 (--detect_adapter_for_pe --trim_poly_g --length_required 25). Reads were aligned to hg38 with *bowtie2*^54^ 2.5.5 (--phred33 -X 1000, adding --dovetail for CUT&RUN), filtered to primary properly paired alignments with MAPQ >= 30 (samtools view -q 30 -f 3 -F 4 -F 8 -F 256 -F 2048, omitting -f 3 for single-end libraries), deduplicated with samtools markdup -r after name-sort, fixmate -m and coordinate-sort, and restricted to chr1-22 and chrX. CUT&RUN alignments were further restricted to sub-nucleosomal fragments (TLEN < 120 bp); sonicated ChIP-seq was not size-selected.

Peaks were called with *MACS3* 3.0.4 (callpeak -g hs -q 0.05) against matched input, knockdown or IgG where available, or with *SEACR*^55^ 1.3 (norm stringent) for CUT&RUN, then filtered against the exclusion list. Reproducible peaks were defined by *IDR*^56^ 2.0.4.2 (--rank q.value --idr-threshold 0.05) against the pooled call, retaining intervals reproducible in at least two pairwise comparisons; where the IDR set fell below the 1,000 peaks *BPNet* requires, an overlap consensus across replicates was used instead and the method applied recorded per factor.

#### 3. Transcription-factor binding models

*BPNet*^20^ models were trained with bpnet-lite 1.0.0. Signal was kept stranded with no read shift, and matched input, knockdown or IgG tracks were supplied as controls where available; datasets with no matched control in the same cell type were trained control-free rather than with a cross-cell-type control. Training used an input window of 2,114 bp, an output window of 1,000 bp, 64 filters, 8 dilated convolutional layers, batch size 64, Adam learning rate 0.001 with scheduling, negative-to-positive ratio 0.333, max jitter 128, reverse-complement averaging, and a maximum of 50 epochs with early stopping after 10 epochs. The random seed was held constant across folds, so that the spread between folds measures sensitivity to the chromosome split rather than to initialisation.

The counts loss weight was computed per factor as the median summed per-base depth over the 1,000 bp output window across 400 randomly sampled peak summits, divided by ten (realised values 32.7-3,074). Backgrounds were generated at a 2:1 ratio with bpnet negatives; for ZBTB7A, where these were measurably not GC-matched to the peaks (Kolmogorov-Smirnov D 0.231), each peak was instead matched to a candidate window from the same GC bin, reducing D to 0.003.

Both model families used the same five-fold chromosome partition, in which every autosome and chrX is held out exactly once. The fold used for visualisation holds out chr11 and is the leakage-free model for the *HBG1*/*HBG2* promoter.

#### 4. Contribution scores and in-silico saturation mutagenesis

Contribution scores were computed by *DeepSHAP*^57^ on the counts head, using hypothetical attributions against 64 dinucleotide-shuffled references at fixed seed and projecting them onto the reference by multiplying by its one-hot encoding. The counts head was used throughout because the profile head was not reproducible across folds at these loci. *ChromBPNet* contributions were taken from the bias-factorised model, since the full model’s attributions also contain Tn5 insertion preference.

## Declarations

### Ethics, funding and disclosures

The authors acknowledge funding from UM1HG012010 (L.P. and D.E.B.). L.P. has financial interests in Edilytics, Inc. L.P.’s interests were reviewed and are managed by Massachusetts General Hospital and Partners HealthCare in accordance with their conflict of interest policies. The remaining authors declare no competing interests.

