## Supplementary Figures 1-3 for "Multimodal dissection of the γ-globin promoters identifies mechanisms of fetal hemoglobin reactivation"

### Supplementary Figure 1

**A.**

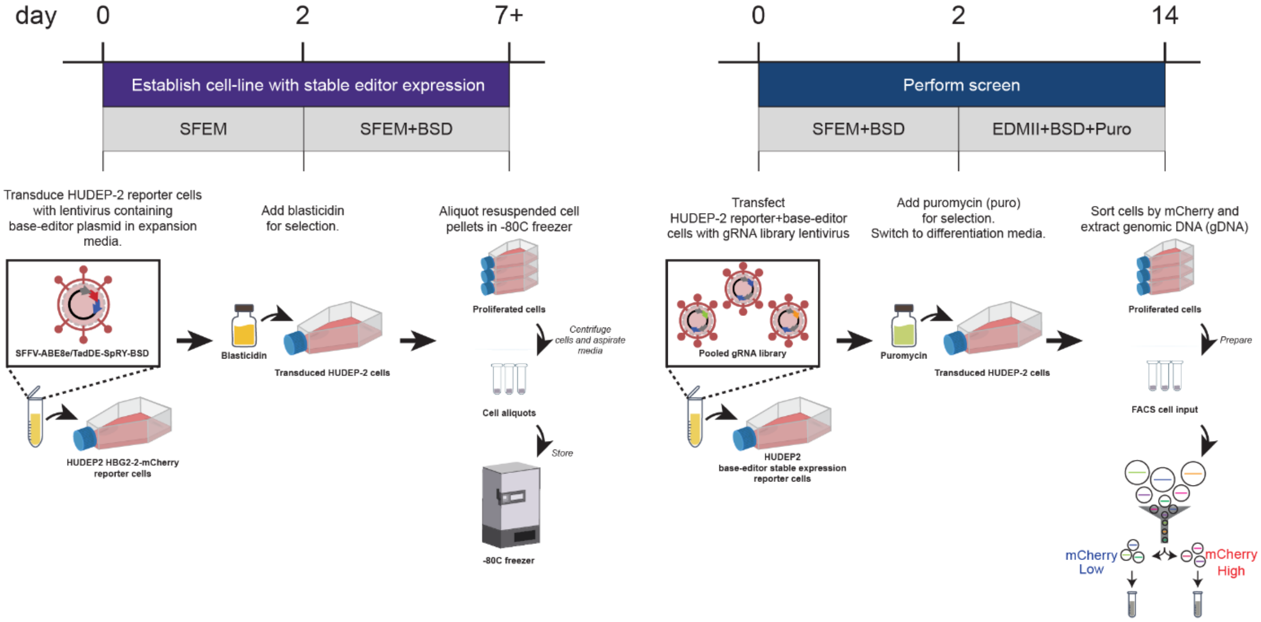


**B.**

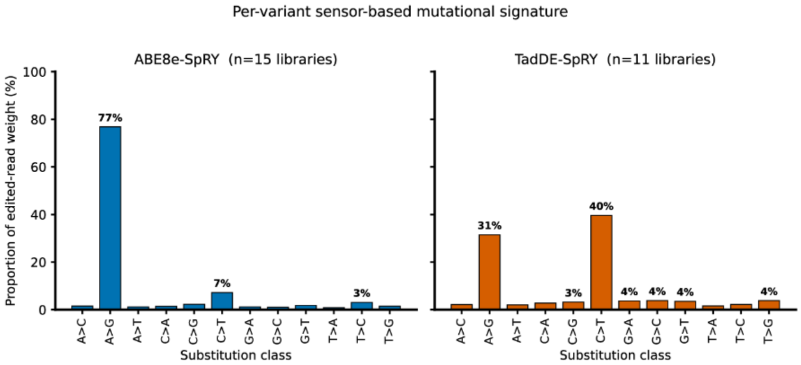


**Supplementary Figure 1. Base-editing screen workflow and substitution profiles in HUDEP-2 *HBG2*-2A-mCherry reporter cells. (A)** Timeline for generating stable base-editor-expressing cells and conducting the pooled tiling screen. In the left schematic, HUDEP-2 reporter cells were transduced in expansion medium (SFEM) with SFFV-ABE8e-SpRY-BSD or SFFV-TadDE-SpRY-BSD lentivirus on day 0, selected with blasticidin (BSD) from day 2, and expanded from day 7 before cryopreservation in aliquots. In the right schematic, base-editor-expressing reporter cells were transduced with the pooled guide RNA (gRNA) library lentivirus in SFEM + BSD on day 0. On day 2, cells were switched to erythroid differentiation medium containing blasticidin and puromycin (EDMII + BSD + Puro). On day 14, cells were sorted by mCherry fluorescence into mCherry-low and mCherry-high fractions for genomic DNA extraction. **(B)** Sensor-derived substitution profiles of ABE8e-SpRY and TadDE-SpRY across all 12 possible single-nucleotide substitution classes. Profiles were averaged across presort standard-guide libraries and weighted by read count (ABE8e-SpRY, $n = 15$ libraries; TadDE-SpRY, $n = 11$ libraries). Each bar shows the weighted proportion of edited reads assigned to that substitution class. Percentages are shown for classes exceeding 3%.

Supplementary Figure 2

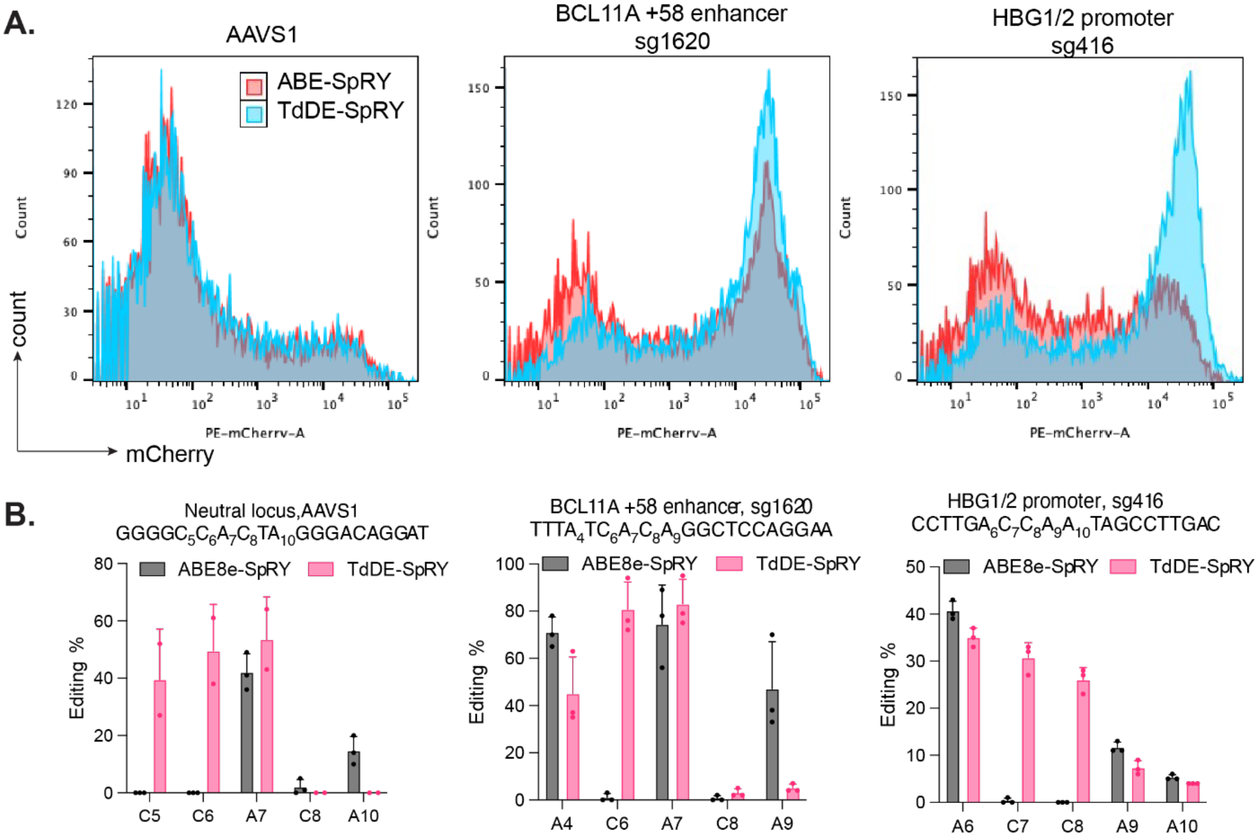


**Supplementary Figure 2. Single-guide validation of ABE8e-SpRY and TadDE-SpRY sg416 editing at the *HBG1/2 BCL11A* distal motif in HUDEP-2 erythroid reporter cells.** Validation of *BCL11A* distal-editing sg416 guide RNA in differentiated HUDEP-2 erythroid reporter cells with ABE8e-SpRY versus TadDE-SpRY, together with the AAVS1-targeting negative control and sg1620 (*BCL11A* +58 GATA1::TAL1) positive control. (A) *HBG2*-mCherry flow cytometry histograms for each editor-gRNA combination, read out after erythroid differentiation in safe-targeting AAVS1 negative control, *BCL11A* +58 GATA1::TAL1 targeting sg1620 positive control, and sg416 targeting the *HBG1/HBG2* promoter *BCL11A* distal locus. (B) Per-variant editing efficiency at c.-116, c.-113, c.-112 and c.-110 for each editor-gRNA combination, quantified from endogenous target-site Sanger sequencing.

### Supplementary Figure 3

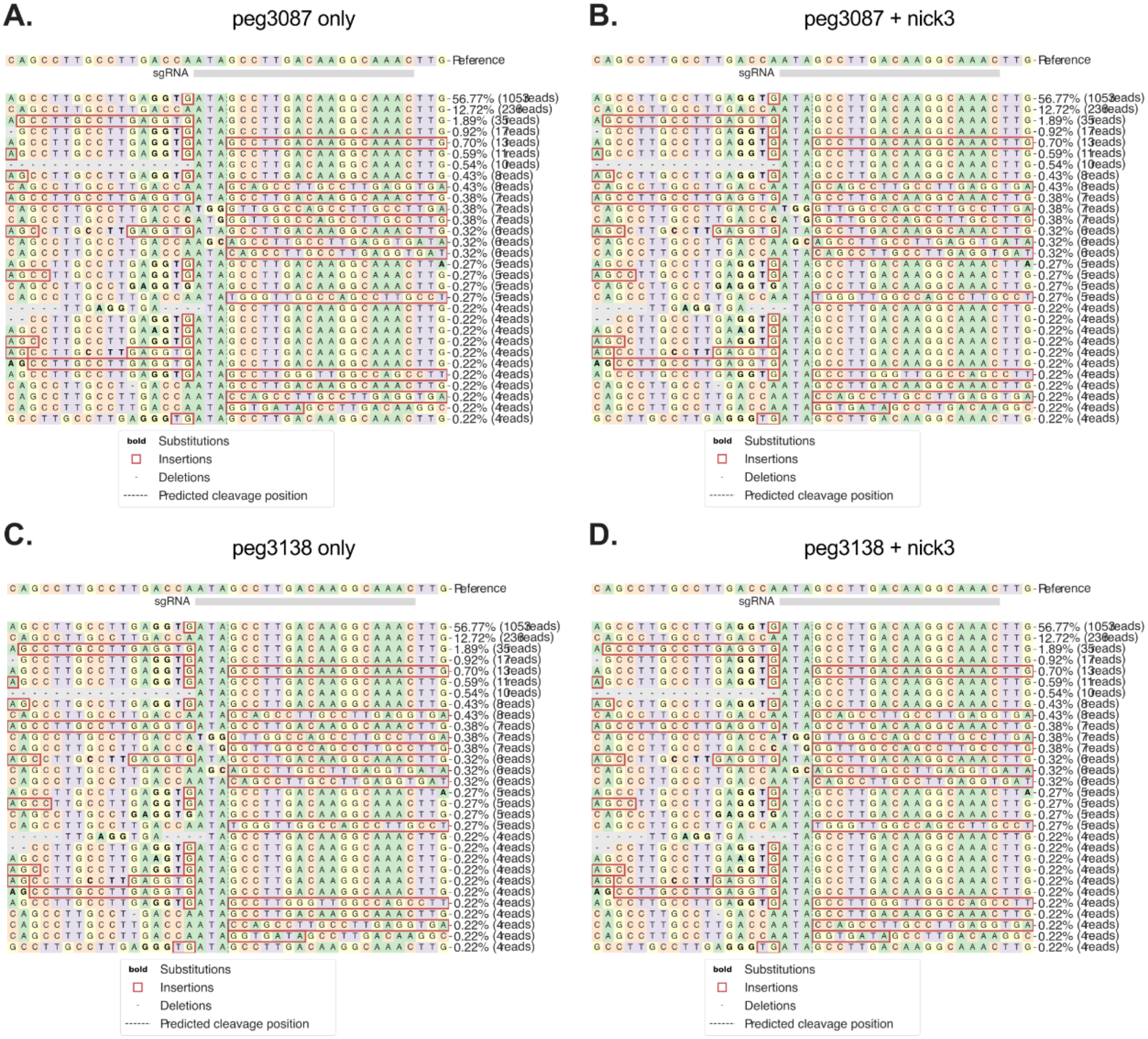


**Supplementary Figure 3. PE2 versus PE3 prime editing at the *BCL11A* distal site in primary CD34+ HSPCs, by Oxford Nanopore amplicon sequencing.** Allele tables of the *HBG2* promoter target site after prime editing with peg3087 or peg3138, with and without the nick3 nicking sgRNA. Each row is a distinct allele, ordered by frequency, with substitutions in bold, insertions boxed and deletions shown as dashes; the reference allele and the pegRNA protospacer are shown above each panel. (A) peg3087 alone, giving the intended edited allele in 27.54% of reads. (B) peg3087 with nick3, giving the intended allele in 54.74% of reads. (C) peg3138 alone, giving the intended allele in 29.49% of reads. (D) peg3138 with nick3, giving the intended allele in 56.77% of reads. Addition of nick3 approximately doubles the frequency of the intended edit at both sites, but also increases allelic heterogeneity, producing numerous low-frequency products that carry additional substitutions, insertions or deletions.
